# SubARTIC: a novel amplicon-based method to distinguish HCMV strains and distributions

**DOI:** 10.64898/2026.12.07.772140

**Authors:** Jiung-Wen Chen, Dewang Zhou, William Britt, Tatiana Marquez-Lago

**Affiliations:** Department of Biology, University of Alabama at Birmingham, AL, USA; Department of Pediatrics, University of Alabama at Birmingham, AL, USA; Department of Microbiology, University of Alabama at Birmingham, AL, USA; Department of Neurobiology, University of Alabama at Birmingham, AL, USA; Department of Genetics, University of Alabama at Birmingham, AL, USA

**Keywords:** Human cytomegalovirus, multi-locus amplicon sequencing, hypervariable loci, strain distributions

## Abstract

Human cytomegalovirus (HCMV) is the most common viral congenital infection and a major cause of disease in immunocompromised patients. In these groups, individuals frequently carry more than one genetically distinct HCMV strain, and strain composition can shift over time. Routine qPCR quantifies viral load but provides no information on strain composition, whereas whole-genome and target-enrichment sequencing generally require viral loads greater than those present in routine diagnostic specimens. We developed SubARTIC, a multi-locus amplicon sequencing assay that profiles HCMV populations at five hypervariable loci (RL5A, RL6, UL11, UL73 and UL120), selected from 11 candidate loci listed in 333 publicly available HCMV genomes. Amplicons were sequenced on an Illumina MiSeq and analyzed with a containerized Nextflow/QIIME 2 workflow and a custom multi-strain reference database. Performance was evaluated using defined mixtures of four laboratory strains, mixtures of three clinical isolates, serially passaged mixtures, and longitudinal breast milk and infant urine samples from three mother-infant dyads. SubARTIC recovered laboratory-strain mixtures from as little as 50 genome copies of input template per reaction. Quantitative accuracy was strongly locus dependent but combining loci reduced variability between estimates and increased detected strain richness. In serially passaged and dyad samples, SubARTIC tracked temporal shifts in dominant and minor strains. Overall, SubARTIC provides a reproducible framework for longitudinal HCMV strain profiling.

**Importance:** Human cytomegalovirus is an important cause of neurodevelopmental disorders in infants and children and a major pathogen in transplant recipients. The finding of viral DNA in a clinical specimen may reflect primary infection, reactivation of a latent strain, or acquisition of a new strain. Distinguishing between these possibilities is necessary for tracing how infection was acquired and cannot be discerned from viral load assays. In this report, we describe SubARTIC, a targeted sequencing assay that profiles the mixture of HCMV strains in a sample by examining several hypervariable regions of the viral genome, together with a containerized analysis workflow that other laboratories can reproduce. When applied to defined laboratory mixtures, clinical isolates, and longitudinal samples from mother-infant dyads, it detected minor strains and tracked shifts in strain composition over time. We further show that the choice of genomic region determines how strains can be reliably distinguished, a key consideration for any amplicon-based HCMV typing scheme.

## Introduction

Human cytomegalovirus is a ubiquitous betaherpesvirus that establishes lifelong latency after primary infection. While typically asymptomatic in immunocompetent individuals, HCMV is a significant cause of morbidity and mortality in immunocompromised populations, particularly following solid organ transplantation and hematopoietic stem cell transplantation [1–4]. Furthermore, HCMV infection of the developing fetus leading to congenital CMV infection is the leading cause of non-genetic sensorineural hearing loss and neurodevelopmental disabilities in newborns worldwide [5–9].

Accurate tracking of HCMV infections beyond simple detection is a significant challenge in both clinical diagnostics and epidemiological research. In high-risk populations, a spike in viral load can be caused by one of three different scenarios: a primary infection, the reactivation of a pre-existing endogenous latent strain, or a re-infection of a previously infected individual with a new exogenous strain. Distinguishing among these possibilities is critical for the identification of sources of infection, including acquisition of antiviral drug-resistant variants and, perhaps more importantly, understanding in-host viral dynamics in an infected individual [10]. Furthermore, high intrahost viral diversity is frequently observed in clinical specimens, a phenomenon thought to be driven primarily by mixed-strain coinfection, rather than *de novo* mutation [11].

Conventional HCMV genotyping approaches, including single-locus Sanger sequencing, have limited sensitivity for detecting minor strains in mixed infections [12]. In addition, they are low-throughput and lack the resolution to differentiate between reactivation and re-infection in mixed-strain scenarios (e.g., one dominant strain with multiple minor strains). Although next-generation sequencing (NGS) in the form of shotgun metagenomic sequencing enables high resolution analysis and haplotype reconstruction[13], its application to low-viral-load clinical samples may require ultra-deep sequencing, resulting in higher costs [14, 15]. It is also important to note that target-enrichment whole genome sequencing (e.g., SureSelect) also requires high viral genome copies (> 1000) and informative design of the bait library [16].

Tiled amplicon-based NGS approaches, such as ARTIC, have enabled scalable and low-cost genomic surveillance of SARS-CoV-2 [17–19]. We hypothesized that the same principles (i.e., targeted multiplexed amplicon sequencing) could be directly applied to the challenge of HCMV population surveillance. Accordingly, we developed SubARTIC, a novel multi-locus amplicon sequencing assay for cost-effective and high-throughput profiling of HCMV. SubARTIC was in part prompted by the success of the multiplex tiling PCR strategies of the ARTIC Network, but it is fundamentally different in its design. Unlike ARTIC, which uses overlapping amplicons to cover the viral genome, SubARTIC amplifies 5 non-contiguous hypervariable loci (RL5A, RL6, UL11, UL73, and UL120) selected from 11 candidate loci for which primers were designed. Furthermore, unlike conventional single-reference-genome variant calling approaches, our method uses the bioinformatics frameworks for targeted amplicon sequencing QIIME2 [20] to classify amplicons and OTUs (operational taxonomic unit) against a multi-strain HCMV reference database, providing an effective tool for mixed HCMV population tracking.

## Methods

### Primer design

To design primer pairs that could amplify a broad range of HCMV variants, all available 333 complete HCMV genomes were downloaded from the NCBI database (**Table S1**). The coding sequences (CDS) were extracted *in silico* using a custom Python script, targeting specifically the 11 hypervariable regions RL5A, RL6, RL12, RL13, UL1, UL9, UL11, UL73, UL120, UL139, and UL146. These loci were selected because they contain distinct yet relatively stable genotypes [21]. From these, the RL12/RL13/UL1 linked region was excluded because of it spans approximately 3 kb, which exceeds the amplicon size for the short-read assay and would require multiple overlapping primer pairs with increased complexity. In addition, UL146 was excluded because of the high sequence diversity across strains limited the identification of primer binding regions. The resulting collected sequences were then processed to create a set of representative templates for primer design. Briefly, sequences were dereplicated, and subsequently underwent multiple sequence alignment using Clustal Omega to generate a similarity matrix [22]. Sequences were then clustered based on similarity, ensuring that the maximum dissimilarity within any cluster was between 5% and 10%. This clustering step increases the likelihood of identifying conserved primer binding sites for all strains within a given group. To prevent primer design bias toward over-represented strains, a further refinement step was performed. Briefly, for each cluster, any sequence sharing >99% identity (i.e., <1% dissimilarity) with another was removed and a single representative sequence was randomly selected for downstream steps. This curated set of representative sequences was used as input for the PrimalScheme tool to generate candidate primer pairs [19]. The resulting primer pairs are shown in **Table S2**. The design was constrained to produce amplicons with a target size of 350 to 450 bp, a length compatible with Illumina 2×250 bp paired-end sequencing. Finally, the thermodynamic properties of the primer pairs were analyzed using the Primer3-py package to predict the potential for heterodimer formation [23].

### HCMV strains and clinical samples

Four well-characterized laboratory HCMV strains AD169, Toledo, Towne, and TR were obtained from molecularly cloned, BAC-maintained virus and used for initial assay validation [24]. In addition, a total of three HCMV-positive clinical isolates, UAB1, UAB2, and UAB3 were obtained from low passage stocks of HCMV isolated from urine specimens of congenitally infected newborn infants to assess primer performance on unknown clinical material.

To further evaluate the assay’s utility for the longitudinal surveillance of viral dynamics and transmission, we analyzed an additional set of clinical specimens (maternal breast milk, and urine from matching corresponding infant) from three HCMV-positive mother-infant dyads (UAB-CL1, UAB-CL2, and UAB-CL3) at 1, 3, and 6 months postpartum. Paired longitudinal samples from each dyad had been collected for a large longitudinal CMV study conducted at UAB (see ethics approval section below). Upon collection, the breast milk and urine specimens were aliquoted and stored at −80°C until DNA extraction. Viral nucleic acid was extracted using the QIAamp Viral RNA Kit (QIAGEN, Germantown, MD, USA) according to the manufacturer’s instructions, with 280 µL of sample eluted in 60 µL of elution buffer. All infant HCMV infections were confirmed to have been postnatally acquired. Neither the mothers nor the infants received antiviral therapy in the study period.

### Ethics (Human Subjects Research) approval

Ethical approval for this study was obtained from the UAB Institutional Review Board for Human Use under IRB-300006601 (PI: Marquez-Lago). All samples were deidentified before analysis.

### Quantitative real-time PCR for HCMV

HCMV copy number was quantified by real-time PCR targeting IE2 exon 5 using primers and probes previously described [25]. Briefly, the HCMV IE2 exon 5 assay used forward primer 5′-GAGCCCGACTTTACCATCCA-3′, reverse primer 5′-CAGCCGGCGGTATCGA-3′, and probe VIC-ACCGCAACAAGATT-MGBNFQ. Each 25 µL reaction contained 12.5 µL of Absolute Low ROX qPCR mix (Thermo Scientific, Waltham, MA, USA), 5 µL of nucleic acid template, standards or no-template control, primer mix at final concentration of 0.9 µM, probe at final concentration of 0.2 µM, and molecular-grade water to volume. Amplification was performed on a Bio-Rad CFX96 real-time PCR system with an initial denaturation at 95°C for 15 min, followed by 40 cycles of 95°C for 15 s and 60°C for 1 min.

### Serial passage of mixed viral populations

To assess whether the multi-locus amplicon sequencing assay could track temporal changes in mixed HCMV populations, two clinical isolates UAB2 and UAB1 were mixed based on viral genome copy number: Sample A contained UAB1 and UAB2 at a 1:9 ratio, and Sample B contained UAB2 and UAB1 at a 1:2 ratio. Each mixture was passaged in human dermal fibroblasts for 14 days. Samples were collected at day 0, day 7, and day 14. Viral DNA was extracted using the DNA extraction method described above.

### Limit of detection

To determine the method’s sensitivity and limit of detection, dilutions of viral DNA were prepared ranging from 5000 down to 50 viral genome copies per reaction. To assess performance in mixed-strain scenarios, defined mock communities of the four laboratory strains were prepared at both equimolar ratios (1:1:1) and skewed ratios (1:3:10) to test for amplification bias. Multiplex PCR was performed in a total volume of 50 µL, with each reaction containing 25 µL of KOD master mix, 5.0 µL of the pooled primer mix for a final concentration of 500 nM for each primer, 20 µL of HCMV DNA and nuclease-free water. Thermal cycling conditions consisted of an initial denaturation at 95°C for 2 minutes, followed by 30-32 cycles of denaturation at 95°C for 20 seconds, annealing at 55°C for 20 seconds, and extension at 70°C for 20 seconds. A final extension was performed at 72°C for 5 minutes.

### Sanger sequencing and data processing

To evaluate single-locus typing, single-strain and mixed-strain samples were submitted for Sanger sequencing of the UL73 gene at the Sequencing Core at the University of Alabama at Birmingham. The `sangerseqR` package (v1.26.0) was used to process the raw sequence data [26]. Chromatograms were visualized using the `chromatogram` function. To detect mixed populations, secondary basecalls were identified using the `makeBaseCalls` function with a signal cutoff ratio of 0.20. The resulting primary sequences and any identified secondary sequences were subsequently quality-trimmed using `sickle` (v1.33) to remove low-quality bases. Finally, the trimmed sequences were aligned against the HCMV reference genomes using BLAST [27].

### Library preparation and sequencing

For next-generation sequencing, amplicons were submitted to the Sequencing Core at the University of Alabama at Birmingham for sequencing. Sequencing libraries were constructed from the amplicons using the Nextera XT DNA Library Prep Kit (Illumina, San Diego, CA, USA). The concentration of the final libraries was quantified by a qPCR assay. Libraries were then pooled in equimolar concentrations and sequenced on an Illumina MiSeq platform using a MiSeq Reagent Kit v2 (500-cycle) to generate 2×250 bp paired-end reads.

### Bioinformatics analysis pipeline

All bioinformatics analyses were performed using the QIIME2 framework (version qiime2-amplicon-2024.5). Briefly, raw paired-end reads were merged using the `q2-vsearch` plugin’s `join-pairs` command with the following parameters: `--p-minovlen 20 --p-minmergelen 350 --p-maxee 2` [28]. The merged reads were then subjected to quality filtering using the `quality-filter q-score` method with a minimum quality threshold of 4. The filtered reads were then dereplicated using `q2-vsearch dereplicate-sequences` into unique representative sequences and generated a feature table. To remove low-abundance artifacts and potential sequencing errors, any unique sequence with a total frequency of less than 10 across all samples was discarded using `feature-table filter-features`. An open-reference strategy was used to cluster the retained sequences into OTUs using `vsearch cluster-features-open-reference`. This command first clustered and annotated sequences against our custom HCMV reference database at 99% identity, and any sequences that failed to match were subsequently clustered *de novo* at the same 99% identity threshold. To track novel clinical variants, any *de novo* OTU representing more than 1% of the relative abundance in any single sample were incorporated into our in-house reference database for future analyses. The thresholds were empirically selected using defined laboratory-strain mixtures (**Table S3**).

### Kullback-Leibler (KL) divergence

To quantitatively measure the dissimilarity between the observed relative abundances and the known theoretical abundances of the mock communities, the Kullback-Leibler (KL) divergence was calculated. KL divergence quantifies how much a probability distribution differs from a reference one, with a value of zero indicating identical distributions and a large value indicating increasing divergence. Therefore, a low KL value indicates close agreement between the observed and reference distribution. The KL divergence, D_KL_(P∣∣Q), was computed for each sample in Python using the `scipy.special.kl_div` function [29]. P is the vector of observed relative abundances and Q is the vector of theoretical (reference) relative abundances for each strain in the mixture. For known laboratory strains, observed and theoretical relative abundance vectors were aligned by strain identity to measure strain-specific quantitative agreement. For clinical isolates lacking corresponding reference sequences in the database, the OTU table was converted into ranked abundance profiles. For each sample, the vector of relative abundance values was extracted, and the corresponding OTU identifiers were removed. This numerical vector was then sorted in descending order (from highest to lowest abundance) to create a ranked profile for each sample. A small pseudocount of 1e-6 was added to all abundances to prevent division-by-zero errors.

## Results

### Development of a multi-locus amplicon sequencing assay for HCMV

We developed a multi-locus amplicon sequencing framework with the aim to provide an accurate and affordable method for HCMV strain quantification within viral populations. Figure 1 shows an overview of the assay design and analysis workflow. The HCMV Merlin reference genome is illustrated (**Figure 1a**) to include major regions of the viral genome and the selected target loci, along with the presence or frameshift status of these target loci in the lab HCMV strains (Towne, AD169, TR, and Toledo). The primer design and bioinformatics workflows are summarized in **Figure 1b** and **1c**, respectively.

**Fig 1.**
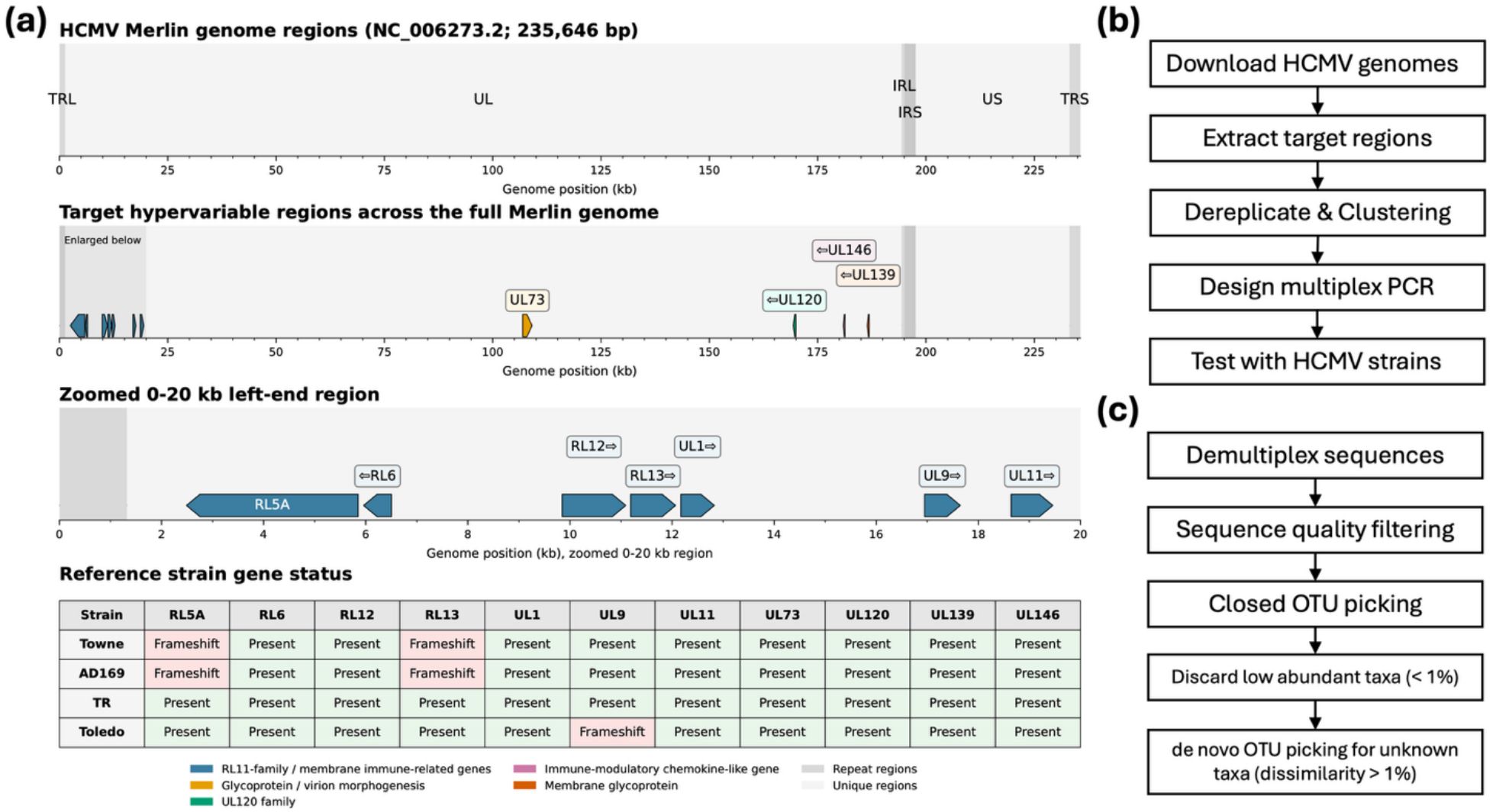
Overview of the HCMV multi-locus amplicon assay design and analysis workflow, using the HCMV Merlin reference as example. (**a**) Linear genome map of the HCMV Merlin reference genome (NC_006273.2) showing the major regions, including terminal repeat long (TRL), unique long (UL), internal repeat long (IRL), internal repeat short (IRS), unique short (US), and terminal repeat short (TRS). Selected hypervariable target loci are shown across the full genome, with a zoomed 0-20 kb region showing RL11-family genes. Colors indicate biological categories of the selected loci. The table summarizes the presence or frameshift of each target gene in the laboratory HCMV strains Towne, AD169, TR, and Toledo used for assay evaluation. (**b**) Primer design workflow. (**c**) Bioinformatics analysis workflow.

To improve reproducibility, the analysis workflow was implemented in Nextflow with a QIIME2 Docker container. This allows the same software environment, package versions, parameters, and custom HCMV reference database to consistently applied across sequencing runs, and by different users. The complete workflow can be executed with a single Nextflow command and produces a standardized OTU feature table for downstream analysis.

### Sanger sequencing fails to detect mixed HCMV strains

We first sequenced varying ratios of TR and Toledo genomic DNA targeting the UL73 gene, to assess the sensitivity of Sanger sequencing for mixed-strain populations detection. Single-strain samples (100% TR or 100% Toledo) were correctly identified, with primary sequences showing high identity to their corresponding reference genomes (**Table 1**). However, for all mixed-strain samples, the primary sequence only aligned to the Toledo genome with high identity (99.7-100%). Secondary basecalls also failed to detect TR, showing high identity to Toledo and low identity to TR. These results indicate that Sanger sequencing failed to detect mixed HCMV populations under the tested conditions, even when TR constituted 50% of the input DNA.

**Table 1.**
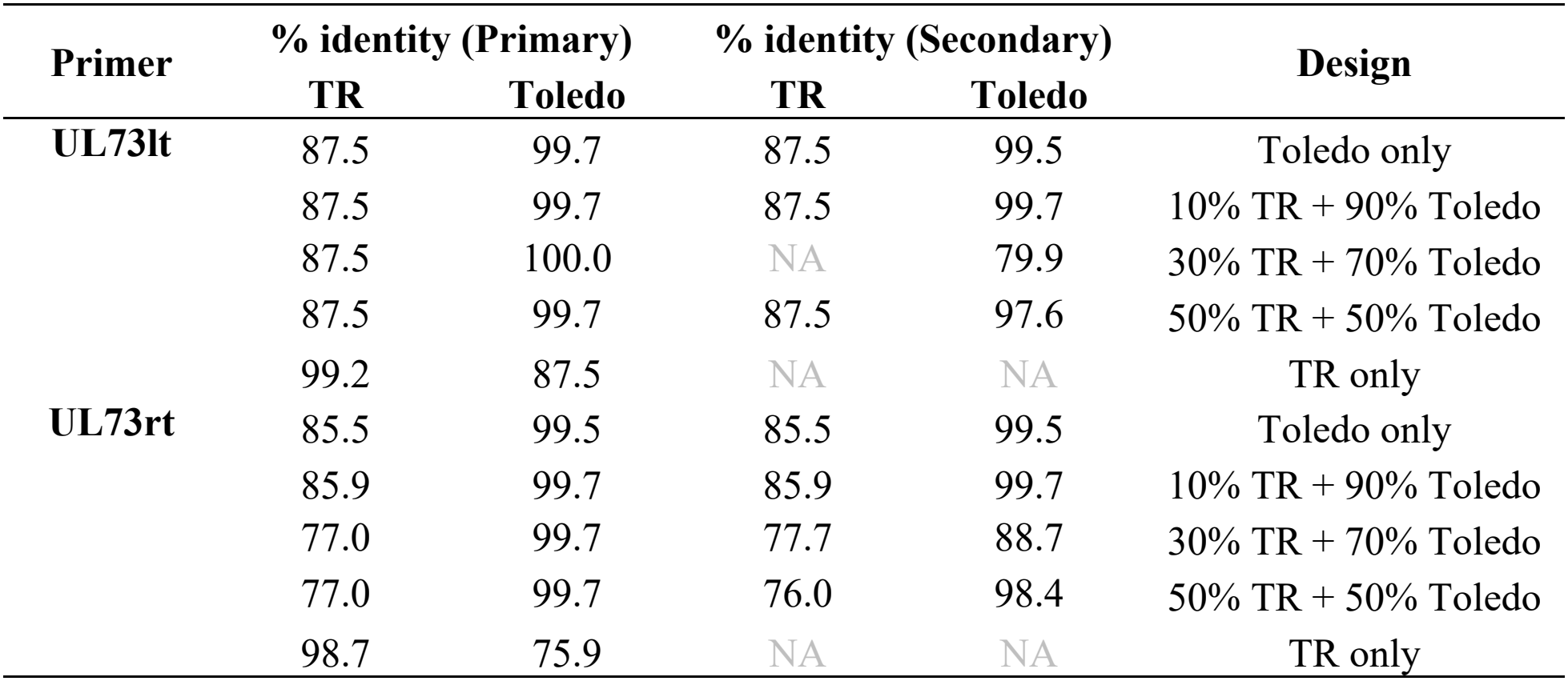
The percent identity of primary and secondary basecalls from Sanger sequencing of the UL73 gene. NA (not applicable) indicates that no secondary basecalls were identified.

| **Primer** | **% identity (Primary)** |  | **% identity (Secondary)** |  | **Design** |
|  | **TR** | **Toledo** | **TR** | **Toledo** |  |
|---|---|---|---|---|---|
| **UL73lt** | 87.5 | 99.7 | 87.5 | 99.5 | Toledo only |
|  | 87.5 | 99.7 | 87.5 | 99.7 | 10% TR + 90% Toledo |
|  | 87.5 | 100.0 | NA | 79.9 | 30% TR + 70% Toledo |
|  | 87.5 | 99.7 | 87.5 | 97.6 | 50% TR + 50% Toledo |
|  | 99.2 | 87.5 | NA | NA | TR only |
| **UL73rt** | 85.5 | 99.5 | 85.5 | 99.5 | Toledo only |
|  | 85.9 | 99.7 | 85.9 | 99.7 | 10% TR + 90% Toledo |
|  | 77.0 | 99.7 | 77.7 | 88.7 | 30% TR + 70% Toledo |
|  | 77.0 | 99.7 | 76.0 | 98.4 | 50% TR + 50% Toledo |
|  | 98.7 | 75.9 | NA | NA | TR only |

### Quantification of mixed laboratory HCMV strains using NGS, across different viral loads

We evaluated SubARTIC using defined mixtures of four laboratory HCMV strains at high (500 to 5,000 genome copies) and low (50 to 500 genome copies) viral inputs. Under high viral load conditions, the assay accurately quantified the relative abundance of all four strains. The proportions measured by amplifying the UL73 and UL120 hypervariable regions were highly concordant with the theoretical abundances of the reference mixtures (**Figure 2a**). We did note that even though these experiments used defined mixtures of known HCMV strains, a minor fraction of reads (1.8%) for the UL120 amplicon classified as “Unknown” were likely sequencing noise. Under low viral load conditions, SubARTIC maintained a high degree of accuracy, with the observed strain abundances again closely mirroring the reference proportions (**Figure 2b**). This finding demonstrated that our method was sensitive enough to quantify mixed HCMV populations even for low viral load samples, a frequent situation in clinical studies that limits conventional approaches including metagenomic analyses. Finally, to test the specificity and robustness of our analysis pipeline in a more realistic scenario, we re-analyzed the low-copy number samples using five primer pairs and annotated against a reference database containing all publicly available complete HCMV genomes. A total of three strains were identified across RL5A, RL6, and UL11 hypervariable regions, whereas UL73 and UL120 showed closer agreement with the expected four-strain reference composition (**Figure 2c**), indicating the performance depended on the targeted loci. Subsequently, regions were randomly selected to test accuracy and richness using KL divergence (**Figure 3**). When only a single hypervariable region was used, agreement between the observed and theoretical composition highly varied depending on the region selected, whereas multiple regions lowered the variability and increased observed richness. Together, these data demonstrated that our primers and bioinformatics workflow were highly specific and could correctly classify strains even when challenged with a large and diverse reference dataset.

**Figure 2.**
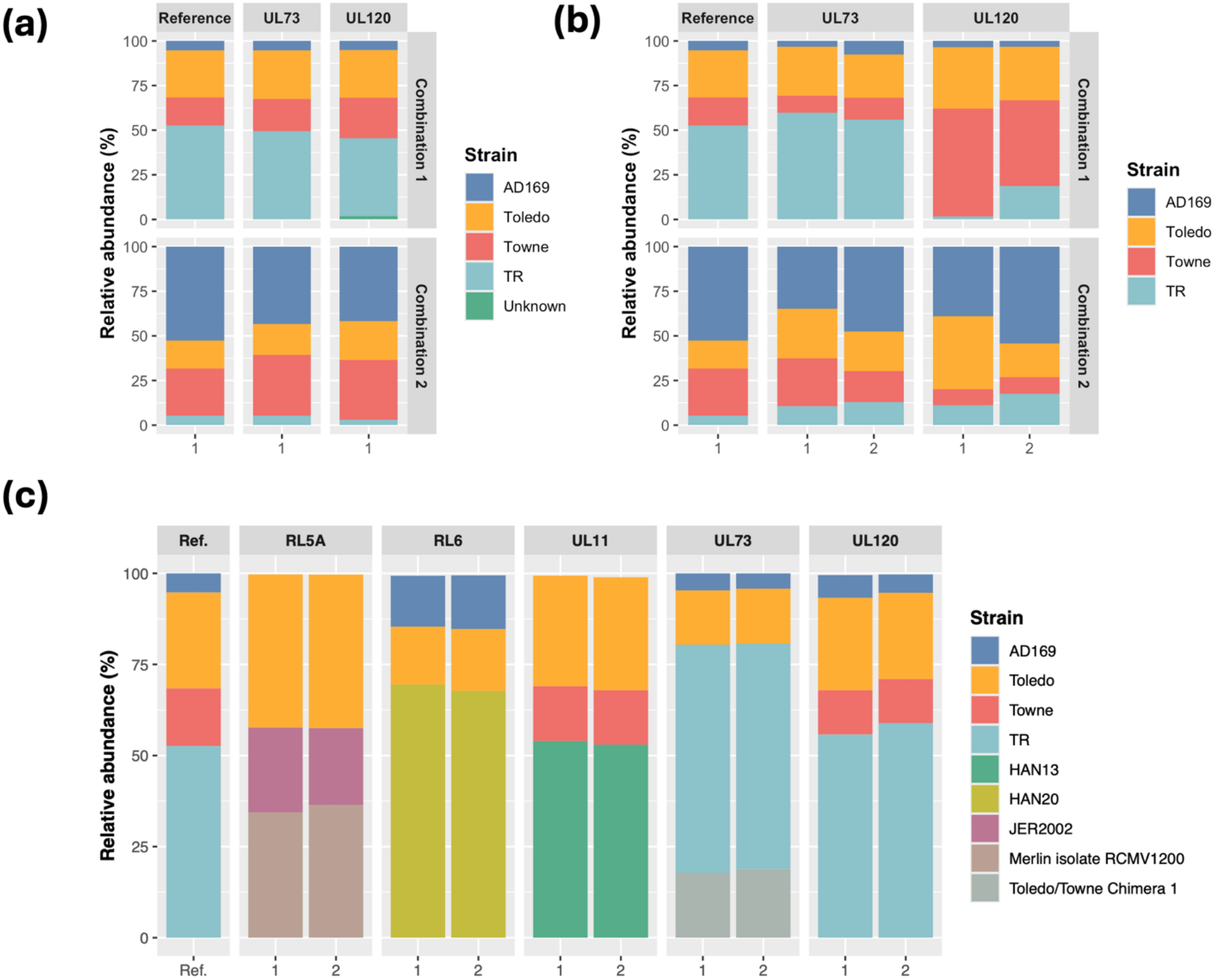
Relative abundance of four HCMV strains (AD169, Toledo, Towne, and TR) at high **(a)** and low **(b-c)** DNA copy numbers (two replicates). High copy numbers are 500 to 5000 copies, whereas low copy numbers are 50 to 500 copies. Strains were measured in different mixture ratios. PCR was performed by targeting up to 5 hypervariable regions, and the results are compared against the theoretical abundance (Reference). Panels **(a-b)** were annotated against the exact 4 genomes. Panel **(c)** used all the publicly available completed HCMV genomes for annotation.

**Figure 3.**
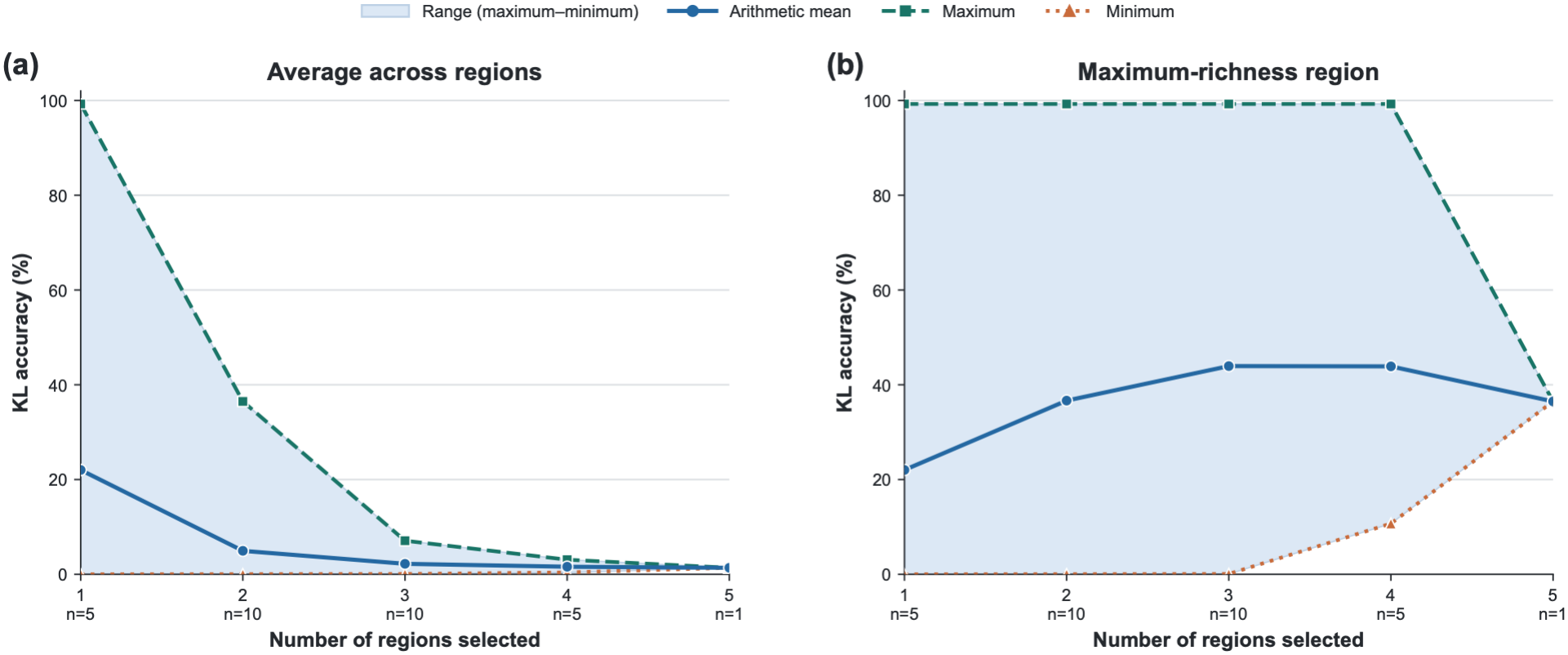
Accuracy across combinations of HCMV regions selected. The *n* denotes the number of possible combinations for the number of regions selected. (**a**) KL accuracy was calculated for all possible combinations of the five regions. For each subset, the abundance profiles of all included regions were averaged to generate a single consensus profile before calculation of KL divergence. The HCMV profile was compared with the theoretical reference distribution using D_KL_(P∣∣Q) as described in the Method section, and accuracy was defined as 100e^(-D_KL_), with a pseudocount of 10^-6. Note that since KL divergence was calculated across all detected strains, regions assigning abundance to strains absent from the defined reference mixture increased divergence when profiles were combined. Thus, declining KL accuracy with increasing region number should not be interpreted as regions reduce strain detection capability. The blue line represents the mean KL accuracy across all combinations of each region size, whereas the green and orange lines represent the maximum and minimum accuracies, respectively. (**b**) KL accuracy was calculated using the region detecting the maximum strain richness. When multiple regions were tied for maximum richness, their abundance profiles were averaged to generate a single consensus profile before KL divergence was calculated. The blue line represents the mean KL accuracy across all combinations of each region size, whereas the green and orange lines represent the mean of the maximum and minimum KL accuracy, respectively. Observed and theoretical relative abundance vectors were aligned by laboratory strain identity without rank-sorting when KL divergence was calculated.

### Application of the method to clinical HCMV isolates

We next determined if SubARTIC could accurately quantify viral mixtures composed of clinical strains that were not present in our reference database. To do so, we prepared mixtures of three clinical isolates (UAB1, UAB2, and UAB3) in various known ratios at low viral loads (100 to 1,000 genome copies). The results indicated that the accuracy of the assay was highly dependent on the hypervariable region chosen for amplification and sequencing (**Figure 4**). Note that the strain names in the figure denote the region-specific matches adapted from from the NCBI database.

**Figure 4.**
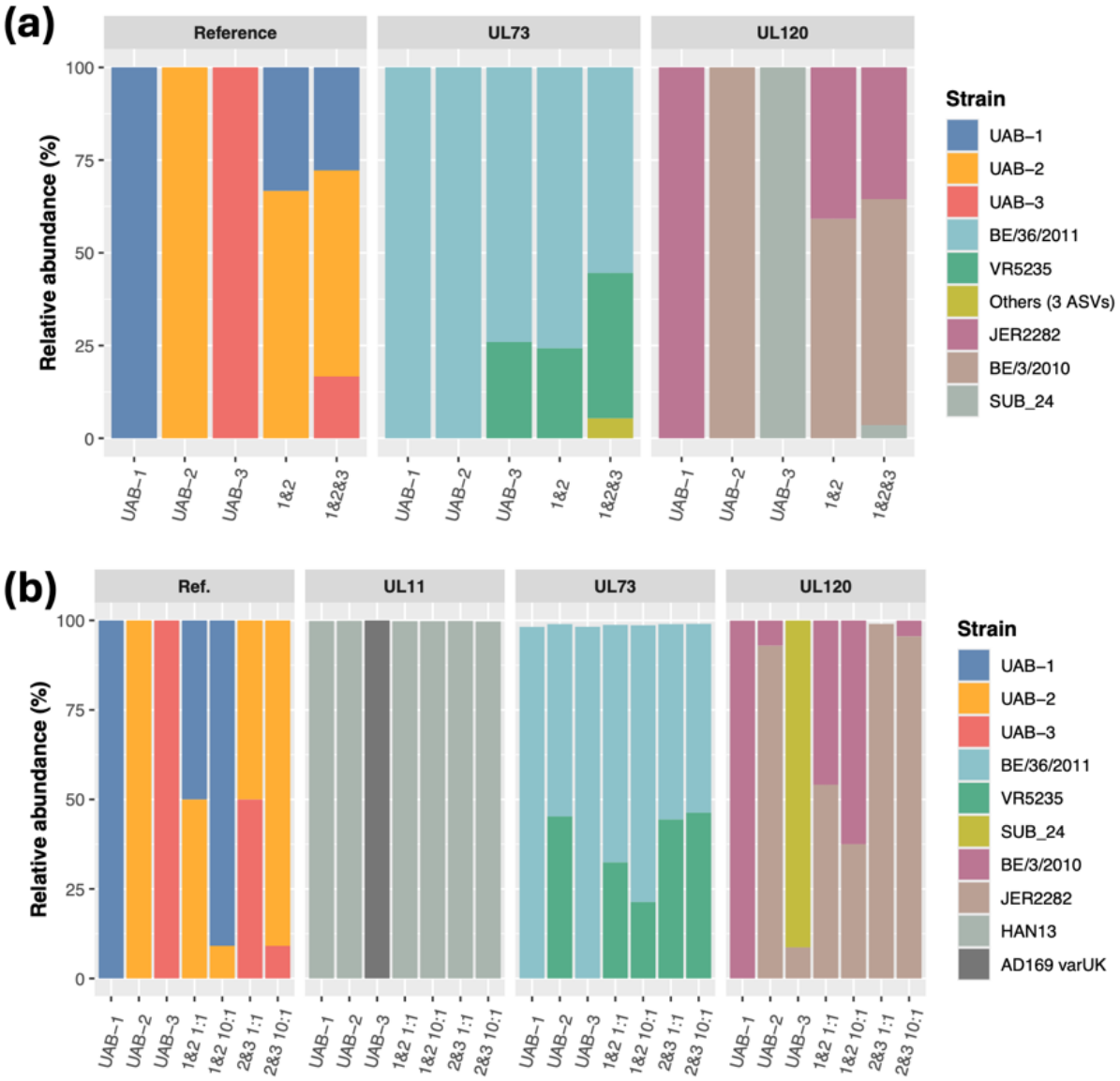
Relative abundance of three clinical HCMV isolates (UAB-1, UAB-2, and UAB-3) under low-copy input conditions. Reference bars indicate the expected input composition. The strain names denote the region-specific matches from the customized NCBI database. (a) Low-copy set (300 to 1000 copies) analyzed using UL73 and UL120. Individual UAB-1, UAB-2, and UAB-3 each contained 1000 copies. The UAB-1 and UAB-2 mixture (1&2) contained 500 and 1000 copies, respectively. The three isolate mixture (1&2&3) contained 500, 1000, and 300 copies/mL of UAB-1, UAB-2, and UAB-3, respectively. (b) Low-copy set (100 to 1000 copies) analyzed across UL11, UL73, and UL120. Individual UAB-1, UAB-2, and UAB-3 each contained 1000 copies. The 1:1 mixture contained 500 copies of each isolate. The 10:1 mixture contained 1000 copies of the first isolate and 100 copies of the second isolate (e.g., 1&2 10:1 contained 1000 copies of UAB-1 and 100 copies of UAB-2).

The UL73 and UL120 amplicons generally showed better agreement with the expected abundance profiles compared to UL11, although their performance was dependent on the mixtures. For example, when using UL73 amplicons for analysis, the clinical strain mixtures UAB1 and UAB2 were assigned to the same sequence group and therefore could not be distinguished, while UL120 could reliably distinguish the strains (**Figure 4a**). In contrast, the UL11 amplicons failed to resolve all three clinical strain mixtures, as UAB-1 and UAB-2 were identified as HAN13 and UAB-3 was a AD169 strain (**Figure 4b**). Examination of the UL11 primer binding sites revealed five mismatches between the forward primer and the AD169 sequence, and this can potentially reduce amplification efficiency. This is consistent with the observation that the AD169-associated reads was absent from the profiles of both UAB-3/UAB-2 mixtures. Therefore, this discrepancy is likely a result of these distinct clinical isolates sharing identical sequences and potential primer-template mismatches at the UL11 locus, rendering them indistinguishable by only a single marker. Furthermore, in highly skewed 10:1 mixtures, the assay remained sensitive enough to detect the minor strain in mixtures of UAB-1 and UAB-2, though the observed relative abundances did not accurately reflect the theoretical proportions. For UL120, UAB-3 was detected at 300 copies but was undetectable at 100 copies. This highlights the critical necessity of a multi-locus approach, as only a combination of markers could resolve relative composition of a complex clinical HCMV populations.

Because the clinical isolates were absent from the reference database, direct strain-level comparisons were not possible. Therefore, we evaluated quantitative agreement using KL divergence between ranked observed and theoretical abundance profiles. As shown in **Figure S1**, the method demonstrated good quantitative accuracy for the UL73 and, in contrast to the lab strain mixtures shown in **Figure 2**, suboptimal accuracy for UL120 regions across all tested conditions, from 1:1 equimolar ratios (**Figure S1a** to **f**) to highly skewed 10:1 ratios (**Figure S1g** to **4l**) and complex 10:5:3 communities (**Figure S1m** to **o**). The clinical isolates chosen for this analysis could not be differentiated for UL11 region, which consistently showed greater divergence from the expected abundance distributions than UL73 and UL120 across all tested groups. This again pointed at UL11 having a limited discriminatory ability. Collectively, these findings show that SubARTIC provides an accurate method for tracking and quantifying the compositional profile of viral populations, even in the absence of a reference genome in database. It also demonstrates that no single region consistently resolved all mixtures and support the use of a multilocus approach.

### Application to longitudinal strain dynamics in viral communities

We evaluated SubARTIC for longitudinal HCMV profiling using viral mixtures serially passaged over 14 days and maternal milk and infant urine samples from three mother-infant dyads collected at 1, 3, and 6 months after birth. Both experiments demonstrated that SubARTIC can detect temporal changes in viral population composition (**Figure 5**). In the serial passage experiment, the taxonomic profile at the UL73 locus shows the genetic identity of the detected strains, and the PCoA plots visualize their viral communities change over time (**Figure 5a** to **b**). Similarly, dynamic changes in HCMV variants were studied from three mother-baby dyads (UAB-CL1, UAB-CL2, and UAB-CL3) over six months (**Figure 5c** to **d**). Dyad UAB-CL1 demonstrated a HCMV variant turnover. While HAN22 remained dominant in breast milk, the dominant infant urine variant shifted from VR5235 at month 1 to HAN22 at month 3, resulting in nearly identical maternal and infant profiles by month 6. This illustrates not only vertical transmission at month 1, but also intra-host variant succession at month 3 and 6, with the maternal variant replacing a variant initially dominant in the infant. For dyads UAB-CL2 and UAB-CL3, BE/36/2011 was dominant in both mother and baby across all months. Transient minor strains were detected at month 3, including HANSCTR1B and BE/30/2010 in UAB-CL2 infant urine, and VR5235 in UAB-CL2 and UAB-CL3 dyads. By month 6, both dyads were again dominated by BE/36/2011 sequences. Collectively, these taxonomic profiles demonstrate SubARTIC’s ability to detect both dominant and transient viral population over time.

**Figure 5.**
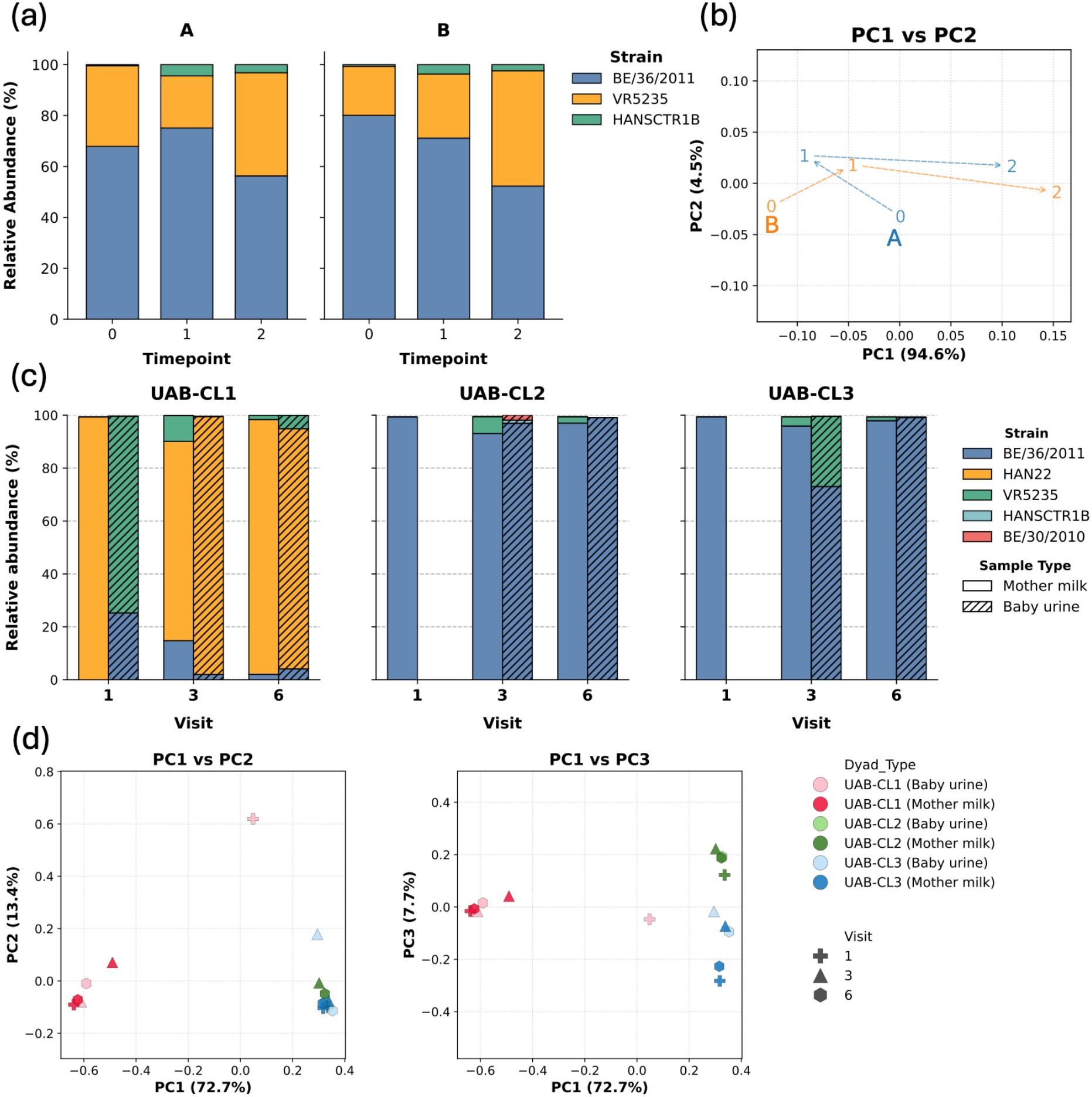
Temporal profiling of HCMV populations in serial passaged mixtures and longitudinal mother-infant samples using UL73 as a representative locus. (**a**) Dynamic change of relative abundance of HCMV variants of two serial passage samples. (**b**) PCoA plot showing the change of Bray-Curtis beta-diversity of two serial passage samples with clinical isolates. Dashed arrows show the directional change over time (from T0 to T1 and from T1 to T2) for each sample. (**c**) Dynamic change of relative abundance of HCMV variants across three mother-baby dyads. ASVs less than 1% relative abundance were considered noise and excluded. Solid bars represent mother milk and hatched bars represent baby urine. (**d**) PCoA plot showing the dynamic change of Bray-Curtis beta-diversity of three mother-baby dyads over three visits.

## Discussion

We evaluated SubARTIC for profiling mixed HCMV populations within defined strain mixtures and longitudinally collected clinical specimens. Unlike single-locus Sanger sequencing (UL73), which failed to resolve mixed strains under the tested conditions, SubARTIC detected strain composition patterns in laboratory mixtures across a range of input copy numbers. However, in clinical isolate mixtures, performance was locus dependent. UL73 and UL120 were informative for some clinical mixtures, whereas UL11 showed discriminatory power. Therefore, this study provides a proof-of-concept framework for targeted profiling of HCMV strain composition in settings where viral-load monitoring alone cannot distinguish characteristics of the infection routes, such as persistence of a virus strain from a previous infection, replacement, reinfection, or mixed-strain infection. Along these lines, we would predict that expanding the number of variable loci included in such an analysis will permit more accurate assignment of the genotypic complexity, further optimizing the tracking of viral population dynamics in different clinical scenarios.

HCMV is commonly monitored by qPCR, but changes in viral load do not inform on sources of viral infection. This distinction is important because different routes could support a different interpretation of the same viral load trajectory. For example, a high intrahost HCMV diversity is often explained by mixed infection or superinfection rather than rapid de novo mutation of a single strain [11]. In immunocompromised patients, whole genome sequencing has revealed both stable and shifting HCMV populations, including changes in minor variants and antiviral-resistance mutations [30]. In mother-infant dyads, strain-level resolution can also identify whether longitudinal viral profiles are more similar to congenital or postnatal infections, such as those acquired in different host compartments as sites of virus shedding such as the maternal cervix and breast milk may contain different viral populations [31, 32]. Thus, SubARTIC could serve as an intermediate between routine qPCR testing and costly whole genome sequencing, helping in the detection of the changes in HCMV composition profiles of viral populations as a function of time and/or exposures.

The selection of targeting multiple hypervariable loci is supported by prior works showing that HCMV diversity is unevenly distributed across the genome. For example, a previous study [33] showed extensive recombination across much of the HCMV genome, but also identified hypervariable loci that do not undergo recombination with each other. Many of these loci encode proteins involved in immune evasion. Similarly, HCMV genomic diversity was found to be conserved in regions related to DNA processing enzymes, and variable in regions related to regulatory proteins and glycoproteins [31]. These observations support the design principle used in this study; that is, selected hypervariable loci can provide strain-discriminating information without requiring the sequencing the entire genome. Moreover, our results utilizing UL11 demonstrate why no single locus should be considered sufficient for analysis of the genetic diversity within a clinical sample containing HCMV.

Sanger sequencing was insufficient to detect mixed populations in our study. It failed to identify the mixed TR/Toledo input, including mixtures in which the secondary strain represented a substantial fraction of the template. A previous study demonstrated the detection limit around 20% of the population for minor HCMV variants [12]. However, our results suggest that even the 50/50 mixed strains can return a high-identity false negative for a single strain. In addition, the use of Sanger sequencing found no evidence of body site compartmentalization of HCMV strains in blood, saliva, and urine [34], whereas compartmentalization was observed using NGS-based method and haplotype reconstruction [32]. This supported the need for more sensitive sequencing approaches when mixed-strain detection is the goal.

When compared with whole genome sequencing, SubARTIC is potentially more scalable and reliable. Whole genome target enrichment studies have provided insights into HCMV variation, multiple-strain infection, recombination, gene loss, and resistance-associated variants [16, 30, 31]. They remain the appropriate method when complete genome structure, distant phasing, resistance loci, gene-disrupting mutations, or recombination are central to the research question. Our targeted amplicon approach is not a replacement for those methods. Instead, it may be useful when the goal is to screen larger numbers of samples for strain-composition changes across selected hypervariable regions, especially when sequencing cost, input amount, or throughput limits whole genome analysis.

The serial passage and longitudinal mother-infant dyads data further illustrate SubARTIC’s potential for temporal strain-composition tracking, including changes in dominant and minor HCMV variants over time, as well as changes from longitudinally collected clinical samples, and dyad hosts. However, since previous studies in mixed HCMV infections utilized whole genome haplotype reconstruction [21, 32], the amplicon data presented here should not be interpreted as definitive proof of transmission route, but as a demonstration of longitudinal profiling potential offering the possibility to identify the timing of acquisition of new HCMV genotypes.

Long-read sequencing approaches remain limited by viral input requirements and cost. For example, Nanopore technology has recovered HCMV genomes from two clinical samples with high viral load (>10^8^ copies/mL) and high HCMV to human DNA ratios [35]. Such high viral load may limit applicability to routine diagnostics, as a clinical trial of 219 patients reported median viral load of 10^5^ and 10^4^ copies/mL in whole blood and plasma, respectively [36]. Although long range PCR coupled with Nanopore sequencing has enabled sequencing of six full-length HCMV genes, the sequencing cost was still relatively high at 200 EUR (230 USD) per sample [37]. Similarly, PacBio sequencing with long range PCR [38] was limited to high viral load (>10^4^ copies/mL), limiting its application for lower viral load clinical samples. SubARTIC generated HCMV profiles from as little as 50 genome copies of input per reaction, and from clinical samples at 300 copies per reaction.

Lastly, we note some limitations in this study. First, only a subset of the designed hypervariable loci was evaluated experimentally, and the results show that performance cannot be assumed to generalizable across all loci. Second, because the assay relies on the short-read sequencing of independent hypervariable loci, it generates a profile of variant frequencies but cannot physically or computationally phase these distant genes into a single, contiguous whole-genome haplotype [13]. Therefore, strain number was conservatively estimated as the maximum number of distinct genotypes detected at any single locus. Third, primer-template mismatches may introduce amplification bias. As demonstrated by our UL11 data, highly divergent or novel clinical strains may evade optimal amplification. Consequently, primer sets and reference databases must be iteratively updated as global genomic diversity is further characterized.

Overall, SubARTIC provides a targeted approach for monitoring HCMV composition changes in mixed viral populations and longitudinal clinical samples with multiple hypervariable targets. The containerized Nextflow/QIIME 2 workflow for SubARTIC standardizes software versions, processing parameters, and reference assignments, facilitating reproducible analysis across studies [39, 40]. Because updates to the reference database may affect sequence classification, the database version should be documented to ensure consistent comparisons. Further work should expand and validate additional hypervariable targets, including the use of long-read sequencing to determine whether longer amplicons or linked target regions can improve strain resolution.

## Code availability

The SubARTIC workflow is available in the GitHub repository at https://github.com/MarquezLago-Lab/SUBARTIC.

## Data availability

The raw sequencing data generated in this study have been deposited in the NCBI Sequence Read Archive (SRA) under BioProject PRJNA1563473.

## Acknowledgement

This study was supported by NIH grant funding (1R01HD102690) to Marquez-Lago, and (5R01HD061959) to WJB. Additional support was provided by a research grant to WJB from Investigator-Initiated Studies Program of Merck Sharp & Dohme LLC. The opinions expressed in this paper are those of the authors and do not necessarily represent those of Merck Sharp & Dohme LLC. The authors declare no competing interests. The funder had no role in study design, other data collection and analysis, decision to publish, or preparation of the manuscript.

## Author contributions

JWC: Data acquisition and curation, formal analysis, investigation, writing and editing. DZ: Data acquisition and curation. WJB: Conceptualization, writing, review and editing, project administration, resources, funding acquisition. TML: Conceptualization, analysis, writing, review and editing, project administration, resources, funding acquisition.

---

**Figure S1.**
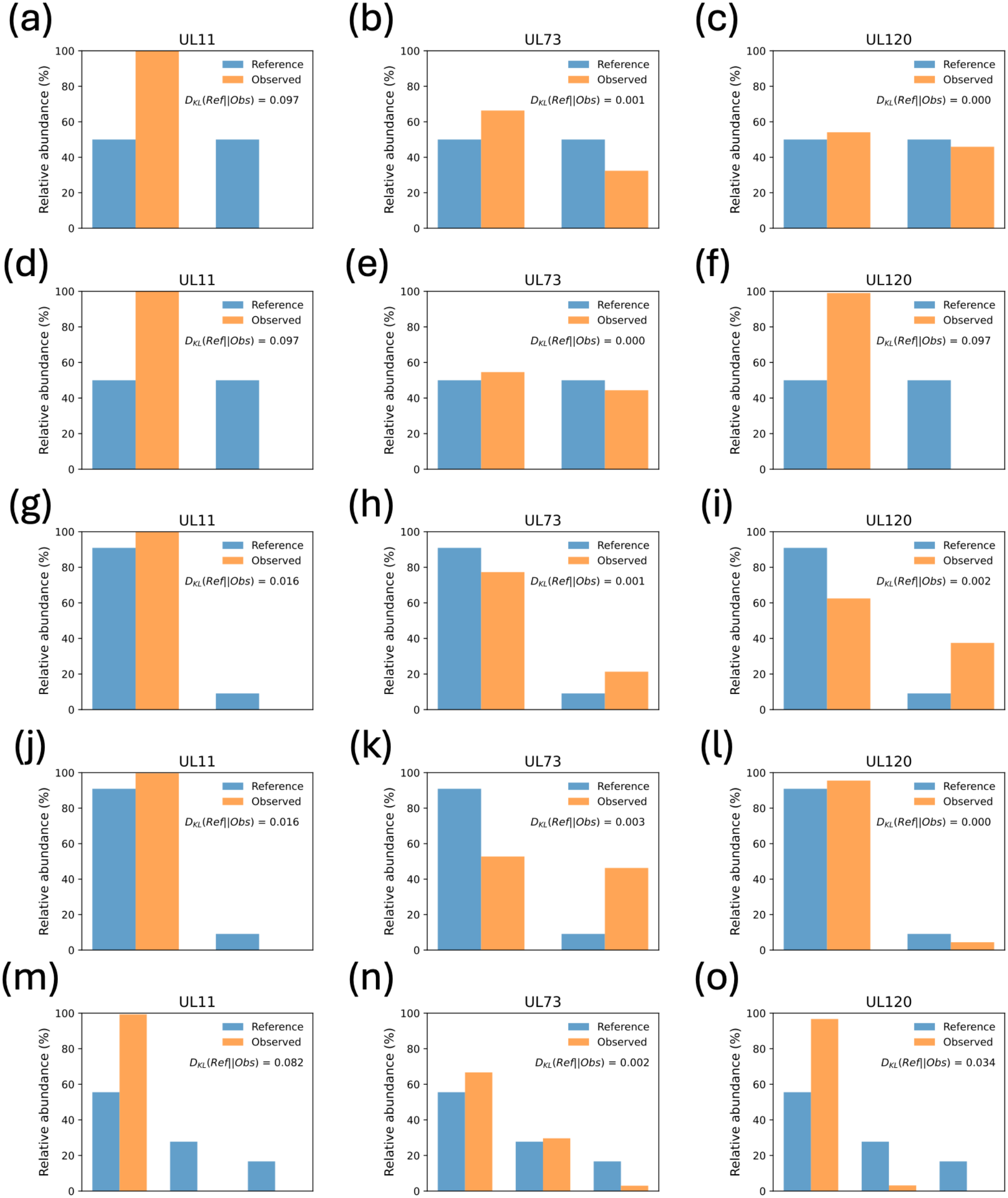
Comparison of ranked relative abundance profiles for mixtures of clinical HCMV isolates. Barplot ranking from high relative abundance to low compared with the theoretical relative abundance. The Kullback-Leibler divergence between observed and reference was shown. Lower values indicate higher similarity.

**Table S1.** GenBank accession numbers of HCMV reference genomes used in this study.

| **#** | **ACCESSION** | **DEFINITION** |
|---|---|---|
| 1 | X17403.1 | AD169 |
| 2 | GU937742.2 | Toledo |
| 3 | KF021605.1 | TR |
| 4 | AY315197.2 | Towne |
| 5 | GU980198.1 | CINCY+Towne |
| 6 | NC_006273.2 | Merlin |
| 7 | AY446894.2 | Merlin |
| 8 | GQ221974.1 | 3157 |
| 9 | BK000394.5 | AD169 substrain varUK |
| 10 | MN274568.2 | Ig-KG-H2 |
| 11 | KF297339.1 | TB40/E clone Lisa |
| 12 | FJ616285.1 | Towne |
| 13 | KJ426589.1 | HAN |
| 14 | MW980585.1 | BL |
| 15 | MW528464.1 | BM34 |
| 16 | MW528463.1 | BM18 |
| 17 | MW528462.1 | BM11 |
| 18 | MW528461.1 | BM8 |
| 19 | MW528460.1 | BM5 |
| 20 | MW528459.1 | BM2 |
| 21 | MW528458.1 | BM1 |
| 22 | MW439039.1 | TB40/EE |
| 23 | MW439038.1 | TB40/EF |
| 24 | MT894141.2 | Ig-KG-H2varP14S |
| 25 | MT070142.1 | P15 chromosome 1 |
| 26 | MT070141.1 | P14 chromosome 1 |
| 27 | MT070140.1 | UNVERIFIED: P10 chromosome 1 |
| 28 | MT070139.1 | P6 chromosome 1 |
| 29 | MT070138.1 | P4 chromosome 1 |
| 30 | MW197157.1 | P-232 |
| 31 | MW197156.1 | P-226 |
| 32 | MW197154.1 | P-083 |
| 33 | MN920393.1 | AD169-BAC20 |
| 34 | MN900952.1 | AD169-BAC2 |
| 35 | KY490088.1 | HANSCTR13 |
| 36 | KY490087.1 | HANSCTR12 |
| 37 | KY490086.1 | HANSCTR11B |
| 38 | KY490085.1 | HANSCTR11A |
| 39 | KY490084.1 | HANSCTR10 |
| 40 | KY490083.1 | HANSCTR9 |
| 41 | KY490082.1 | HANSCTR8 |
| 42 | KY490081.1 | HANSCTR2 |
| 43 | KY490080.1 | HANSCTR1B |
| 44 | KY490079.1 | HANSCTR1A |
| 45 | KY490078.1 | HANRTR10 |
| 46 | KY490077.1 | HANRTR9 |
| 47 | KY490076.1 | HANRTR8 |
| 48 | KY490075.1 | HANRTR6 |
| 49 | KY490074.1 | HANRTR1B |
| 50 | KY490073.1 | HANRTR1A |
| 51 | KY490072.1 | HANChild2&3 |
| 52 | KY490071.1 | HANChild1 |
| 53 | KY490070.1 | PRA8 |
| 54 | KY490069.1 | PRA7 |
| 55 | KY490068.1 | PRA6 |
| 56 | KY490067.1 | PRA5 |
| 57 | KY490066.1 | PRA4 |
| 58 | KY490065.1 | PRA3 |
| 59 | KY490064.1 | PRA2 |
| 60 | KY490063.1 | PRA1 |
| 61 | KY490062.1 | PAV32 |
| 62 | KY490061.1 | PAV31 |
| 63 | MF783093.1 | TAR Toledo-P |
| 64 | MF783092.1 | TAR Toledo-F |
| 65 | MF783091.1 | Toledo-p7 minority |
| 66 | MF783090.1 | Toledo-p7 majority |
| 67 | KT726951.2 | UK/Lon8/Urine/2012 |
| 68 | KT726950.2 | UK/Lon7/Urine/2011 |
| 69 | KT726949.2 | UK/Lon6/Urine/2011 |
| 70 | KT726947.2 | UK/Lon1/Blood/2013 |
| 71 | KT726945.2 | NL/Rot6/Nasal/2012 |
| 72 | KJ872542.1 | PAV21 |
| 73 | KJ872541.1 | PAV20 |
| 74 | KJ872540.1 | PAV18 |
| 75 | KJ872539.1 | PAV16 |
| 76 | KY123653.1 | HANSCTR4 |
| 77 | KY123652.1 | HANRTR5 |
| 78 | KY123651.1 | HANRTR4 |
| 79 | KY123650.1 | HANRTR2 |
| 80 | KY123649.1 | HANChild4 |
| 81 | GU179001.1 | transgenic strain Merlin |
| 82 | KY002201.1 | Toledo variant |
| 83 | KY002200.1 | Toledo RNA2.7 deletion mutant |
| 84 | KX544841.1 | VHL-E_Merck_UNC |
| 85 | KX544840.1 | UXCA_Merck_UNC |
| 86 | KX544839.1 | TB40-E_UNC |
| 87 | KX544838.1 | VR7863 |
| 88 | KX544837.1 | VR5235 |
| 89 | KX544836.1 | VR5201 |
| 90 | KX544835.1 | VR5022 |
| 91 | KX544834.1 | SUB_22 |
| 92 | KX544833.1 | VR3908 |
| 93 | KX544832.1 | SUB_24 |
| 94 | KX544831.1 | NR |
| 95 | HQ380895.1 | JHC |
| 96 | KX101024.1 | Toledo/Towne Chimera 4 |
| 97 | KX101023.1 | Toledo/Towne Chimera 3 |
| 98 | KX101022.1 | Toledo/Towne Chimera 2 |
| 99 | KX101021.1 | Toledo/Towne Chimera 1 |
| 100 | KR534213.1 | JER5695 |
| 101 | KR534212.1 | JER5550 |
| 102 | KR534211.1 | JER5409 |
| 103 | KR534210.1 | JER5268 |
| 104 | KR534209.1 | JER4755 |
| 105 | KR534208.1 | JER4559 |
| 106 | KR534207.1 | JER4053 |
| 107 | KR534206.1 | JER4041 |
| 108 | KR534205.1 | JER4035 |
| 109 | KR534204.1 | JER3855 |
| 110 | KR534203.1 | JER3230 |
| 111 | KR534202.1 | JER2282 |
| 112 | KR534201.1 | JER2002 |
| 113 | KR534200.1 | JER1289 |
| 114 | KR534199.1 | JER1070 |
| 115 | KR534198.1 | JER893 |
| 116 | KR534197.1 | JER851 |
| 117 | KR534196.1 | JER847 |
| 118 | KU550090.1 | NANU |
| 119 | KU550089.1 | NAN4LA |
| 120 | KU550088.1 | NAN2LA |
| 121 | KU550087.1 | NAN1LA |
| 122 | KJ361958.1 | HAN40 |
| 123 | KJ361957.1 | HAN39 |
| 124 | KJ361956.1 | HAN36 |
| 125 | KJ361955.1 | HAN33 |
| 126 | KJ361954.1 | HAN32 |
| 127 | KJ361953.1 | HAN30 |
| 128 | KJ361952.1 | HAN27 |
| 129 | KJ361951.1 | HAN21 |
| 130 | KJ361950.1 | HAN11 |
| 131 | JX512208.1 | HAN31 |
| 132 | JX512207.1 | HAN28 |
| 133 | JX512206.1 | HAN22 |
| 134 | JX512205.1 | HAN19 |
| 135 | JX512204.1 | HAN16 |
| 136 | JX512203.1 | HAN12 |
| 137 | JX512202.1 | HAN8 |
| 138 | JX512201.1 | HAN3 |
| 139 | JX512200.1 | HAN2 |
| 140 | JX512199.1 | HAN1 |
| 141 | JX512198.1 | Davis |
| 142 | JX512197.1 | 6397 |
| 143 | KJ361970.1 | PAV26 |
| 144 | KJ361969.1 | PAV25 |
| 145 | KJ361968.1 | PAV24 |
| 146 | KJ361967.1 | PAV23 |
| 147 | KJ361966.1 | PAV12 |
| 148 | KJ361965.1 | PAV11 |
| 149 | KJ361964.1 | PAV8 |
| 150 | KJ361963.1 | PAV7 |
| 151 | KJ361962.1 | PAV6 |
| 152 | KJ361961.1 | PAV5 |
| 153 | KJ361960.1 | PAV4 |
| 154 | KJ361959.1 | PAV1 |
| 155 | KJ361949.1 | 2CEN30 |
| 156 | KJ361948.1 | 2CEN15 |
| 157 | KJ361947.1 | 2CEN5 |
| 158 | KJ361946.1 | 2CEN2 |
| 159 | KT959235.1 | DB |
| 160 | KT634296.1 | UKNEQAS2 |
| 161 | KJ361971.1 | UKNEQAS1 |
| 162 | KP745728.1 | BE/4/2010 |
| 163 | KP745727.1 | BE/17/2010 |
| 164 | KP745726.1 | BE/30/2010 |
| 165 | KP745725.1 | BE/49/2011 |
| 166 | KP745724.1 | BE/4/2012 |
| 167 | KP745723.1 | BE/37/2011 |
| 168 | KP745722.1 | BE/40/2011 |
| 169 | KP745721.1 | BE/14/2010 |
| 170 | KP745720.1 | BE/15/2011 |
| 171 | KP745719.1 | BE/26/2010 |
| 172 | KP745718.1 | CZ/1/2011 |
| 173 | KP745717.1 | BE/2/2010 |
| 174 | KP745716.1 | BE/16/2010 |
| 175 | KP745715.1 | BE/44/2011 |
| 176 | KP745714.1 | BE/29/2010 |
| 177 | KP745713.1 | BE/35/2011 |
| 178 | KP745712.1 | BE/19/2010 |
| 179 | KP745711.1 | BE/24/2011 |
| 180 | KP745710.1 | BE/2/2012 |
| 181 | KP745709.1 | BE/48/2011 |
| 182 | KP745708.1 | BE/8/2010 |
| 183 | KP745707.1 | BE/13/2012 |
| 184 | KP745706.1 | BE/41/2011 |
| 185 | KP745705.1 | BE/38/2011 |
| 186 | KP745704.1 | BE/32/2011 |
| 187 | KP745703.1 | BE/26/2011 |
| 188 | KP745702.1 | BE/21/2011 |
| 189 | KP745701.1 | BE/6/2010 |
| 190 | KP745700.1 | BE/4/2011 |
| 191 | KP745699.1 | BE/1/2012 |
| 192 | KP745698.1 | BE/20/2011 |
| 193 | KP745697.1 | BE/23/2010 |
| 194 | KP745696.1 | BE/27/2011 |
| 195 | KP745695.1 | BE/6/2012 |
| 196 | KP745694.1 | BE/12/2010 |
| 197 | KP745693.1 | BE/15/2012 |
| 198 | KP745692.1 | BE/3/2012 |
| 199 | KP745691.1 | CZ/1/2013 |
| 200 | KP745690.1 | BE/34/2011 |
| 201 | KP745689.1 | BE/17/2011 |
| 202 | KP745688.1 | BE/12/2012 |
| 203 | KP745687.1 | BE/36/2011 |
| 204 | KP745686.1 | BE/39/2011 |
| 205 | KP745685.1 | CZ/3/2012 |
| 206 | KP745684.1 | BE/11/2011 |
| 207 | KP745683.1 | BE/12/2011 |
| 208 | KP745682.1 | BE/46/2011 |
| 209 | KP745681.1 | BE/43/2011 |
| 210 | KP745680.1 | BE/11/2012 |
| 211 | KP745679.1 | BE/24/2010 |
| 212 | KP745678.1 | BE/25/2010 |
| 213 | KP745677.1 | BE/1/2010 |
| 214 | KP745676.1 | BE/28/2010 |
| 215 | KP745675.1 | BE/23/2011 |
| 216 | KP745674.1 | BE/33/2011 |
| 217 | KP745673.1 | BE/42/2011 |
| 218 | KP745672.1 | BE/29/2011 |
| 219 | KP745671.1 | BE/14/2011 |
| 220 | KP745670.1 | BE/30/2011 |
| 221 | KP745669.1 | BE/28/2011 |
| 222 | KP745668.1 | BE/18/2011 |
| 223 | KP745667.1 | BE/5/2011 |
| 224 | KP745666.1 | BE/7/2012 |
| 225 | KP745665.1 | BE/16/2012 |
| 226 | KP745664.1 | CZ/2/2013 |
| 227 | KP745663.1 | BE/5/2010 |
| 228 | KP745662.1 | BE/20/2010 |
| 229 | KP745661.1 | BE/33/2010 |
| 230 | KP745660.1 | BE/6/2011 |
| 231 | KP745659.1 | BE/3/2011 |
| 232 | KP745658.1 | BE/14/2012 |
| 233 | KP745657.1 | BE/13/2011 |
| 234 | KP745656.1 | BE/2/2013 |
| 235 | KP745655.1 | BE/3/2010 |
| 236 | KP745654.1 | BE/19/2011 |
| 237 | KP745653.1 | BE/22/2011 |
| 238 | KP745652.1 | BE/2/2011 |
| 239 | KP745651.1 | BE/9/2012 |
| 240 | KP745650.1 | BE/1/2011 |
| 241 | KP745649.1 | BE/10/2012 |
| 242 | KP745648.1 | BE/8/2011 |
| 243 | KP745647.1 | BE/18/2010 |
| 244 | KP745646.1 | BE/8/2012 |
| 245 | KP745645.1 | BE/13/2010 |
| 246 | KP745644.1 | BE/31/2010 |
| 247 | KP745643.1 | CZ/2/2012 |
| 248 | KP745642.1 | CZ/1/2012 |
| 249 | KP745641.1 | BE/31/2011 |
| 250 | KP745640.1 | BE/22/2010 |
| 251 | KP745639.1 | BE/10/2011 |
| 252 | KP745638.1 | BE/15/2010 |
| 253 | KP745637.1 | BE/9/2011 |
| 254 | KP745636.1 | BE/7/2011 |
| 255 | KP745635.1 | BE/5/2012 |
| 256 | KP745634.1 | BE/32/2010 |
| 257 | KP745633.1 | BE/45/2011 |
| 258 | KM192299.1 | Merlin RCMV1149 |
| 259 | KM192298.1 | Merlin RCMV1111 |
| 260 | KC519323.1 | BE/27/2010 |
| 261 | KC519322.1 | BE/21/2010 |
| 262 | KC519321.1 | BE/11/2010 |
| 263 | KC519320.1 | BE/10/2010 |
| 264 | KC519319.1 | BE/9/2010 |
| 265 | GU179291.1 | AF1 |
| 266 | GU179290.1 | U11 |
| 267 | GU179289.1 | VR1814 |
| 268 | GU179288.1 | U8 |
| 269 | GQ466044.1 | 3301 |
| 270 | GQ396663.1 | HAN20 |
| 271 | GQ396662.1 | HAN38 |
| 272 | GQ221975.1 | JP |
| 273 | GQ221973.1 | HAN13 |
| 274 | FJ527563.1 | AD169 |
| 275 | MT649473.1 | HAN-SCT14 |
| 276 | MT649472.1 | HAN-SCT15 |
| 277 | MT649471.1 | HAN-SCT16 |
| 278 | MT649470.1 | HAN-SCT17 |
| 279 | MT649469.1 | HAN-SCT18 |
| 280 | MT649468.1 | HAN-SCT19 |
| 281 | MT044485.1 | SYD-SCT1 |
| 282 | MT044484.1 | HAN-SOT4 |
| 283 | MT044482.1 | GLA-SOT3 |
| 284 | MT044481.1 | GLA-SOT2 |
| 285 | MT044480.1 | SYD-SCT2 |
| 286 | MT044479.1 | HAN-SOT5 |
| 287 | MT044478.1 | HAN-SOT1 |
| 288 | MT044477.1 | GLA-SOT4 |
| 289 | MK422176.1 | LUS243 |
| 290 | MK290744.1 | LUS283 |
| 291 | MK290743.1 | LUS248 |
| 292 | MK290742.1 | LUS193 |
| 293 | MF084224.1 | HER1 |
| 294 | MF084223.1 | LON1 |
| 295 | KF493877.1 | Towne-BAC-der |
| 296 | GQ121041.1 | Towne |
| 297 | KP973642.1 | Merlin isolate RCMV2035 |
| 298 | KP973641.1 | Merlin isolate RCMV1857 |
| 299 | KP973640.1 | Merlin isolate RCMV1855 |
| 300 | KP973639.1 | Merlin isolate RCMV1853 |
| 301 | KP973638.1 | Merlin isolate RCMV1851 |
| 302 | KP973637.1 | Merlin isolate RCMV1849 |
| 303 | KP973636.1 | Merlin isolate RCMV1847 |
| 304 | KP973635.1 | Merlin isolate RCMV1845 |
| 305 | KP973634.1 | Merlin isolate RCMV1843 |
| 306 | KP973633.1 | Merlin isolate RCMV1841 |
| 307 | KP973632.1 | Merlin isolate RCMV1839 |
| 308 | KP973631.1 | Merlin isolate RCMV1835 |
| 309 | KP973630.1 | Merlin isolate RCMV1825 |
| 310 | KP973629.1 | Merlin isolate RCMV1823 |
| 311 | KP973628.1 | Merlin isolate RCMV1821 |
| 312 | KP973627.1 | Merlin isolate RCMV1819 |
| 313 | KP973626.1 | Merlin isolate RCMV1814 |
| 314 | KP973625.1 | Merlin isolate RCMV1812 |
| 315 | KP973624.1 | Merlin isolate RCMV1201 |
| 316 | KP973623.1 | Merlin isolate RCMV1200 |
| 317 | KU221100.1 | Merlin isolate RCMV1871 |
| 318 | KU221099.1 | Merlin isolate RCMV1831 |
| 319 | KU221098.1 | Merlin isolate RCMV1815 |
| 320 | KU221097.1 | Merlin isolate RCMV1810 |
| 321 | KU221096.1 | Merlin isolate RCMV1804 |
| 322 | KU221095.1 | Merlin isolate RCMV1802 |
| 323 | KU221094.1 | Merlin isolate RCMV1800 |
| 324 | KU221093.1 | Merlin isolate RCMV1798 |
| 325 | KU221092.1 | Merlin isolate RCMV1796 |
| 326 | KU221091.1 | Merlin isolate RCMV1654 |
| 327 | KU221090.1 | Merlin isolate RCMV1595 |
| 328 | KM192302.1 | Merlin isolate RCMV1678 |
| 329 | KM192301.1 | Merlin isolate RCMV1677 |
| 330 | KM192300.1 | Merlin isolate RCMV1528 |
| 331 | KF493876.1 | Towne-BAC_UL96_Mutant |
| 332 | MT044483.1 | HAN-SOT3 |
| 333 | MT044476.1 | GLA-SOT1 |

**Table S2.**
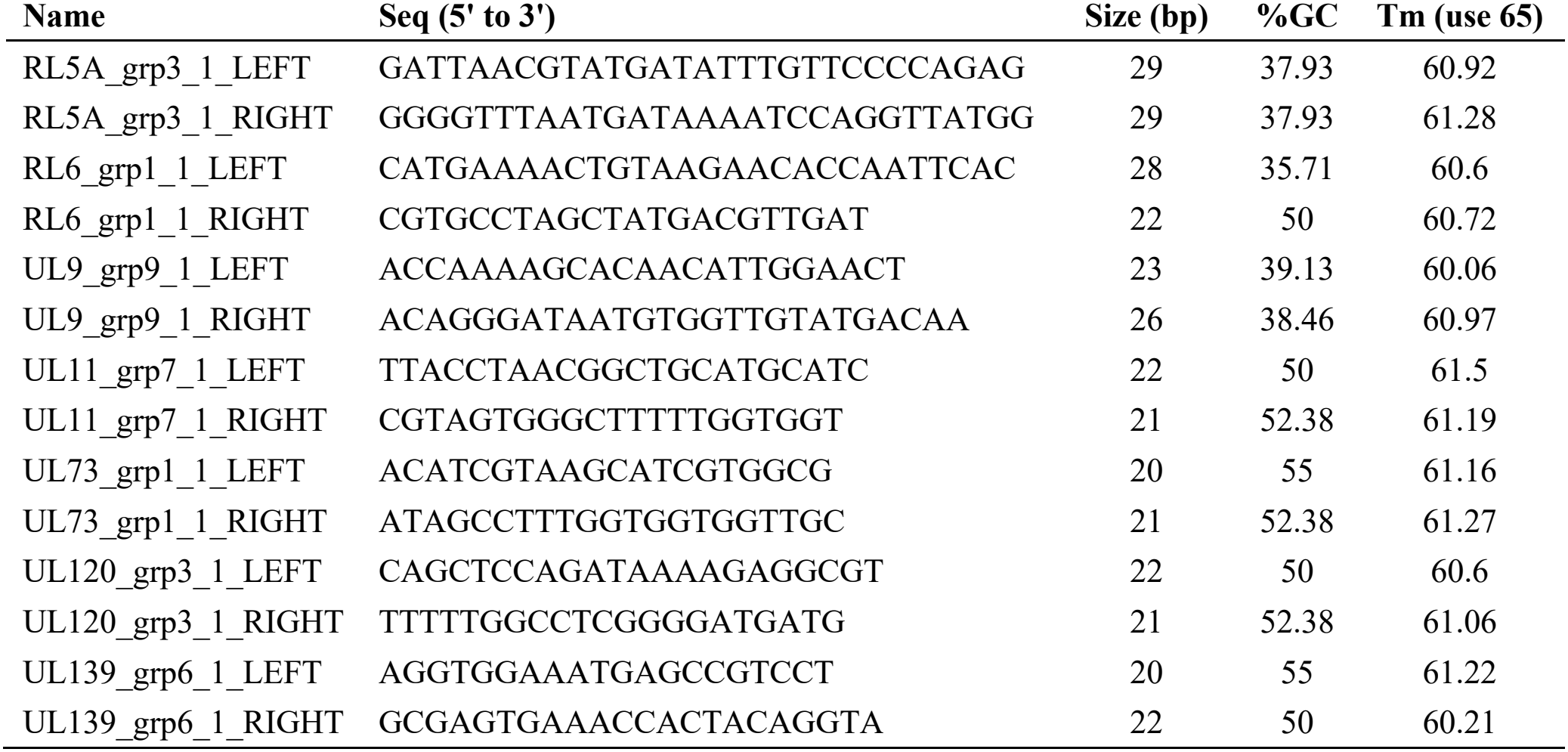
Primer sequences for HCMV hypervariable regions.

**Table S3.** Evaluation of sequence clustering and relative abundance filtering thresholds using defined HCMV strain mixtures. At 99% threshold, 44 OTUs were generated, and exactly eight OTUs (four strains by two loci) had relative abundances greater than 1%, accounting for 99.31% of reads.

| **Clustering identity** | **Total OTUs** | **OTUs > 1%** | **Reads for OTUs> 1%** |
|---|---|---|---|
| 99% | 44 | 8 | 99.31% |
| 100% | 1827 | 11 | 81.13% |

## References

1. Griffiths P, Reeves M: Pathogenesis of human cytomegalovirus in the immunocompromised host. Nat Rev Microbiol 2021, 19(12):759–773.

2. Bisono-Garcia BS, Yetmar ZA, Nair V, Brumble L, Vikram HR, Razonable RR, Beam E: Cytomegalovirus infection in heart transplant recipients: Epidemiology, risk factors, and long-term outcomes from a major transplant center in the United States. JHLT Open 2024, 4:100047.

3. Camargo JF, Komanduri KV: Emerging concepts in cytomegalovirus infection following hematopoietic stem cell transplantation. Hematol Oncol Stem Cell Ther 2017, 10(4):233–238.

4. Kalil AC, Florescu DF: Is cytomegalovirus reactivation increasing the mortality of patients with severe sepsis? Crit Care 2011, 15(2):138.

5. Ssentongo P, Hehnly C, Birungi P, Roach MA, Spady J, Fronterre C, Wang M, Murray-Kolb LE, Al-Shaar L, Chinchilli VM et al: Congenital Cytomegalovirus Infection Burden and Epidemiologic Risk Factors in Countries With Universal Screening: A Systematic Review and Meta-analysis. JAMA Netw Open 2021, 4(8):e2120736.

6. Kabani N, Ross SA: Congenital Cytomegalovirus Infection. J Infect Dis 2020, 221(Suppl 1):S9–S14.

7. Alde M, Binda S, Primache V, Pellegrinelli L, Pariani E, Pregliasco F, Di Berardino F, Cantarella G, Ambrosetti U: Congenital Cytomegalovirus and Hearing Loss: The State of the Art. J Clin Med 2023, 12(13).

8. Pesch MH, Lauer CS, Weinberg JB: Neurodevelopmental outcomes of children with congenital cytomegalovirus: a systematic scoping review. Pediatr Res 2024, 95(2):418–435.

9. Pollick SA, Noorulla F, Harrison GD, Nikirk S, Hijawi J, Sturza J, Pesch MH: Neonatal characteristics and neurodevelopmental phenotypes in congenital cytomegalovirus. Pediatr Res 2026, 99(4):1415–1423.

10. Charles OJ, Venturini C, Gantt S, Atkinson C, Griffiths P, Goldstein RA, Breuer J: Genomic and geographical structure of human cytomegalovirus. Proc Natl Acad Sci U S A 2023, 120(30):e2221797120.

11. Cudini J, Roy S, Houldcroft CJ, Bryant JM, Depledge DP, Tutill H, Veys P, Williams R, Worth AJJ, Tamuri AU et al: Human cytomegalovirus haplotype reconstruction reveals high diversity due to superinfection and evidence of within-host recombination. Proc Natl Acad Sci U S A 2019, 116(12):5693–5698.

12. Sahoo MK, Lefterova MI, Yamamoto F, Waggoner JJ, Chou S, Holmes SP, Anderson MW, Pinsky BA: Detection of cytomegalovirus drug resistance mutations by next-generation sequencing. J Clin Microbiol 2013, 51(11):3700–3710.

13. Venturini C, Pang J, Tamuri AU, Roy S, Atkinson C, Griffiths P, Breuer J, Goldstein RA: Haplotype assignment of longitudinal viral deep sequencing data using covariation of variant frequencies. Virus Evol 2022, 8(2):veac093.

14. Gorzer I, Trajanoski S, Popow-Kraupp T, Puchhammer-Stockl E: Analysis of human cytomegalovirus strain populations in urine samples of newborns by ultra deep sequencing. J Clin Virol 2015, 73:101–104.

15. Guermouche H, Burrel S, Mercier-Darty M, Kofman T, Rogier O, Pawlotsky JM, Boutolleau D, Rodriguez C: Characterization of the dynamics of human cytomegalovirus resistance to antiviral drugs by ultra-deep sequencing. Antiviral Res 2020, 173:104647.

16. Suarez NM, Wilkie GS, Hage E, Camiolo S, Holton M, Hughes J, Maabar M, Vattipally SB, Dhingra A, Gompels UA, et al: Human Cytomegalovirus Genomes Sequenced Directly From Clinical Material: Variation, Multiple-Strain Infection, Recombination, and Gene Loss. J Infect Dis 2019, 220(5):781–791.

17. Davis JJ, Long SW, Christensen PA, Olsen RJ, Olson R, Shukla M, Subedi S, Stevens R, Musser JM: Analysis of the ARTIC Version 3 and Version 4 SARS-CoV-2 Primers and Their Impact on the Detection of the G142D Amino Acid Substitution in the Spike Protein. Microbiol Spectr 2021, 9(3):e0180321.

18. Ulhuq FR, Barge M, Falconer K, Wild J, Fernandes G, Gallagher A, McGinley S, Sugadol A, Tariq M, Maloney D et al: Analysis of the ARTIC V4 and V4.1 SARS-CoV-2 primers and their impact on the detection of Omicron BA.1 and BA.2 lineage-defining mutations. Microb Genom 2023, 9(4).

19. Grubaugh ND, Gangavarapu K, Quick J, Matteson NL, De Jesus JG, Main BJ, Tan AL, Paul LM, Brackney DE, Grewal S et al: An amplicon-based sequencing framework for accurately measuring intrahost virus diversity using PrimalSeq and iVar. Genome Biol 2019, 20(1):8.

20. Bolyen E, Rideout JR, Dillon MR, Bokulich NA, Abnet CC, Al-Ghalith GA, Alexander H, Alm EJ, Arumugam M, Asnicar F et al: Reproducible, interactive, scalable and extensible microbiome data science using QIIME 2. Nat Biotechnol 2019, 37(8):852–857.

21. Suarez NM, Musonda KG, Escriva E, Njenga M, Agbueze A, Camiolo S, Davison AJ, Gompels UA: Multiple-Strain Infections of Human Cytomegalovirus With High Genomic Diversity Are Common in Breast Milk From Human Immunodeficiency Virus-Infected Women in Zambia. J Infect Dis 2019, 220(5):792–801.

22. Sievers F, Wilm A, Dineen D, Gibson TJ, Karplus K, Li W, Lopez R, McWilliam H, Remmert M, Soding J et al: Fast, scalable generation of high-quality protein multiple sequence alignments using Clustal Omega. Mol Syst Biol 2011, 7:539.

23. Untergasser A, Cutcutache I, Koressaar T, Ye J, Faircloth BC, Remm M, Rozen SG: Primer3--new capabilities and interfaces. Nucleic Acids Res 2012, 40(15):e115.

24. Boppana SB, Rivera LB, Fowler KB, Mach M, Britt WJ: Intrauterine transmission of cytomegalovirus to infants of women with preconceptional immunity. N Engl J Med 2001, 344(18):1366–1371.

25. Boppana SB, Ross SA, Novak Z, Shimamura M, Tolan RW, Jr., Palmer AL, Ahmed A, Michaels MG, Sanchez PJ, Bernstein DI et al: Dried blood spot real-time polymerase chain reaction assays to screen newborns for congenital cytomegalovirus infection. JAMA 2010, 303(14):1375–1382.

26. Hill JT, Demarest BL, Bisgrove BW, Su YC, Smith M, Yost HJ: Poly peak parser: Method and software for identification of unknown indels using sanger sequencing of polymerase chain reaction products. Dev Dyn 2014, 243(12):1632–1636.

27. Johnson M, Zaretskaya I, Raytselis Y, Merezhuk Y, McGinnis S, Madden TL: NCBI BLAST: a better web interface. Nucleic Acids Res 2008, 36(Web Server issue):W5–9.

28. Rognes T, Flouri T, Nichols B, Quince C, Mahe F: VSEARCH: a versatile open source tool for metagenomics. PeerJ 2016, 4:e2584.

29. Virtanen P, Gommers R, Oliphant TE, Haberland M, Reddy T, Cournapeau D, Burovski E, Peterson P, Weckesser W, Bright J et al: SciPy 1.0: fundamental algorithms for scientific computing in Python. Nat Methods 2020, 17(3):261–272.

30. Hage E, Wilkie GS, Linnenweber-Held S, Dhingra A, Suarez NM, Schmidt JJ, Kay-Fedorov PC, Mischak-Weissinger E, Heim A, Schwarz A et al: Characterization of Human Cytomegalovirus Genome Diversity in Immunocompromised Hosts by Whole-Genome Sequencing Directly From Clinical Specimens. J Infect Dis 2017, 215(11):1673–1683.

31. Renzette N, Pokalyuk C, Gibson L, Bhattacharjee B, Schleiss MR, Hamprecht K, Yamamoto AY, Mussi-Pinhata MM, Britt WJ, Jensen JD et al: Limits and patterns of cytomegalovirus genomic diversity in humans. Proc Natl Acad Sci U S A 2015, 112(30):E4120–4128.

32. Pang J, Slyker JA, Roy S, Bryant J, Atkinson C, Cudini J, Farquhar C, Griffiths P, Kiarie J, Morfopoulou S et al: Mixed cytomegalovirus genotypes in HIV-positive mothers show compartmentalization and distinct patterns of transmission to infants. Elife 2020, 9.

33. Lassalle F, Depledge DP, Reeves MB, Brown AC, Christiansen MT, Tutill HJ, Williams RJ, Einer-Jensen K, Holdstock J, Atkinson C et al: Islands of linkage in an ocean of pervasive recombination reveals two-speed evolution of human cytomegalovirus genomes. Virus Evol 2016, 2(1):vew017.

34. Kadambari S, Atkinson C, Luck S, Macartney M, Conibear T, Harrison I, Booth C, Sharland M, Griffiths PD: Characterising variation in five genetic loci of cytomegalovirus during treatment for congenital infection. J Med Virol 2017, 89(3):502–507.

35. Li KK, Lau B, Suarez NM, Camiolo S, Gunson R, Davison AJ, Orton RJ: Direct Nanopore Sequencing of Human Cytomegalovirus Genomes from High-Viral-Load Clinical Samples. Viruses 2023, 15(6).

36. Lisboa LF, Asberg A, Kumar D, Pang X, Hartmann A, Preiksaitis JK, Pescovitz MD, Rollag H, Jardine AG, Humar A: The clinical utility of whole blood versus plasma cytomegalovirus viral load assays for monitoring therapeutic response. Transplantation 2011, 91(2):231–236.

37. Andreani J, Truffot A, Tilloy V, Jardin H, Lespinasse M, Usal M, Larrat S, Morand P, Lupo J, Hantz S et al: Long-range PCRs and next-generation sequencing to detect cytomegalovirus drug resistance-associated mutations. Antimicrob Agents Chemother 2025, 69(8):e0014125.

38. Brait N, Kulekci B, Goerzer I: Long range PCR-based deep sequencing for haplotype determination in mixed HCMV infections. BMC Genomics 2022, 23(1):31.

39. Cohen-Boulakia S, Belhajjame K, Collin O, Chopard J, Froidevaux C, Gaignard A, Hinsen K, Larmande P, Le Bras Y, Lemoine F: Scientific workflows for computational reproducibility in the life sciences: Status, challenges and opportunities. Future Generation Computer Systems 2017, 75:284–298.

40. Di Tommaso P, Chatzou M, Floden EW, Barja PP, Palumbo E, Notredame C: Nextflow enables reproducible computational workflows. Nat Biotechnol 2017, 35(4):316–319.

